# Lower *STX11* expression in transitional alveolar epithelial populations in idiopathic pulmonary fibrosis

**DOI:** 10.64898/2026.12.10.773090

**Authors:** Jinghao Guan, Xuanyang Li

**Author notes:** Corresponding author: Xuanyang Li, (X. Li). (J. Guan).

## Abstract

Transitional epithelial states emerge during alveolar repair, and cells with similar features accumulate in lungs affected by idiopathic pulmonary fibrosis (IPF). This study examined whether the lower *STX11* expression reported in IPF lung tissue was also evident within annotated transitional alveolar populations. Public single-cell and single-nucleus datasets were analysed using donors as biological replicates. A 6,995-gene discovery analysis included 40 donors, followed by targeted external analysis in 25 donors. Covariate-adjusted composition analyses included 34 and 24 donors. Disease-associated transcriptional signatures and the cellular distribution of captured *STX11* RNA were also assessed, alongside spatial expression differences in four IPF donors. *STX11* was the only gene meeting the discovery threshold, with lower donor-mean normalised log2 expression in IPF (adjusted difference −0.231; 95% confidence interval −0.310 to −0.152; false discovery rate–adjusted P=0.00807). Lower expression was supported by external analysis (log2 fold change −1.727; P=1.13×10^−4^), and this direction was retained in same-source sensitivity analyses. Paired state-interaction tests did not establish a stronger association in the transitional population than in alveolar type 1 (AT1) or type 2 (AT2) populations. Transitional populations occupied a larger relative share of selected alveolar states in both datasets (odds ratios 8.80 and 4.65). In the external population, lower AT1 and higher pre-alveolar type 1 transitional state–like competitive signatures were identified. *STX11* expression was lower in fibrotic regions in seven of eight matched tissue blocks, with negative donor-mean differences in all four donors. Detection within transitional populations was sparse, while myeloid cells contributed the largest fraction of captured *STX11* RNA. These findings extend the previously reported lung-tissue association to annotated transitional alveolar populations, where lower *STX11* expression accompanies altered population composition and transcriptional signatures in IPF.

## Introduction

Idiopathic pulmonary fibrosis (IPF) is characterised by progressive scarring and disruption of the alveolar architecture. Repeated epithelial injury and abnormal repair link changes in the alveolar compartment to fibroblast activation and extracellular matrix accumulation [1]. Alveolar type 2 (AT2) cells maintain surfactant homeostasis and can replenish alveolar type 1 (AT1) cells, which form much of the gas-exchange surface [2]. Defining the molecular changes within these epithelial populations can help explain how alveolar repair is altered in IPF.

Single-cell studies and experimental lineage tracing have identified transitional epithelial states during alveolar regeneration, including the pre-alveolar type 1 transitional cell state (PATS) and a *Krt8*-expressing alveolar differentiation intermediate in mouse injury models [3,4]. Related populations accumulate in human fibrotic lungs, where PATS-like signatures share features with aberrant KRT5-negative, KRT17-positive cells [3,5,6]. These observations connect epithelial regeneration with persistent tissue remodelling. Although the populations are defined by study-specific annotations, examining their relative abundance and expression profiles can help place genes implicated by whole-lung transcriptomic studies in a cellular context.

*STX11* encodes syntaxin 11, a SNARE-family protein involved in intracellular membrane trafficking, with established functions in immune cells [7]. Bulk transcriptomic studies identified lower *STX11* expression in IPF lung tissue [8]. Subsequent experiments reported that increasing *STX11* expression suppressed activation of cultured human lung fibroblasts through mechanisms involving SNAP25, autophagy and PI3K/AKT/mTOR signalling, and attenuated bleomycin-induced fibrosis in mice [9]. These findings provide a biological rationale for examining *STX11* in human fibrotic lungs. However, whole-tissue measurements combine expression from multiple cellular sources. Determining whether lower *STX11* expression is also detectable within transitional alveolar populations could clarify the cellular context of this previously reported association.

This study examined whether the previously reported reduction in *STX11* expression in IPF lung tissue was also evident within author-annotated transitional alveolar populations. A donor-level discovery analysis in a public single-cell dataset was followed by targeted expression analysis in a separate single-nucleus dataset. Disease associations were compared across alveolar states in the single-nucleus dataset, and the relative representation of transitional populations was assessed in both resources. AT1 and PATS-like gene-set analyses characterised the transcriptional context of the external transitional population. Spatial comparisons and analyses of the cellular distribution of captured *STX11* RNA provided additional tissue and cellular context for the expression findings.

## Materials and methods

### Study design and data sources

Public human lung transcriptomic datasets were reanalysed. Discovery analysis used the single-cell RNA-sequencing dataset GSE227136 and associated author-distributed processed data [10,11]. External expression analysis used the single-nucleus RNA-sequencing dataset GSE279404 [12]. Spatial analyses used human IPF samples from S-BSST1410/E-MTAB-14121 [13]. Each dataset was analysed separately, with donors as the biological units of analysis and cells, nuclei, tissue sections and blocks nested within donors [14].

Transitional alveolar populations were identified using the original annotations “TransitionalAT2” in GSE227136 and “Translational AT1-AT2” in GSE279404. These annotations were retained independently of *STX11* expression. Clinical covariates for GSE279404 were obtained from individual GEO sample records. Public sample identifiers and source records were checked for sample reuse.

### Gene expression analyses

The discovery analysis included 40 adults from GSE227136 with IPF or non-fibrotic control status. All included donors had transitional-population expression data and the required age, sex and processing-site information. For each gene, the response was the donor-level mean normalised log2 expression supplied with the dataset for the annotated transitional population. The original aggregation required at least five cells per donor-state. Exact contributing cell counts were unavailable and were not substituted with counts from a subsequently accessed expression matrix.

For each of the 6,995 supplied genes, an equally weighted donor-level linear model included IPF status, age scaled as (age−60)/10, sex, processing site and smoking. Reference levels were control, female, TGen and non-smoking; unknown smoking status was retained as a separate category. Two-sided tests and 95% confidence intervals used heteroskedasticity-consistent HC3 standard errors and a t distribution with 33 residual degrees of freedom [15]. Benjamini–Hochberg (BH) adjustment retained the original 6,995-gene family, including eight all-zero, non-estimable genes [16]. The selection threshold was BH-adjusted P<0.05. Estimates represent differences in donor-mean normalised log2 expression. Leave-one-donor-out analyses assessed coefficient stability after selection.

External expression analysis used GSE279404. Eligible adults contributed at least five transitional nuclei that were annotated as singlets in the source metadata and had mitochondrial transcript percentages below 20%. Repeated and regional libraries were combined by donor, and counts were summed across nuclei to form donor-level pseudobulk profiles. Donors with zero *STX11* counts were retained. Expression filtering used filterByExpr with min.count=10, min.total.count=15, large.n=10 and min.prop=0.7 [17]. The previously selected target, *STX11*, was retained under a fixed gate requiring at least 10 counts across the cohort and nonzero counts in at least three donors. The 9,675-gene background was normalised using the trimmed mean of M-values (TMM) method [18].

A robust edgeR quasi-likelihood model adjusted for age and sex [17]. Fitting used legacy=FALSE, robust=TRUE, abundance.trend=TRUE, winsor.tail.p=(0.05,0.1) and prior.count=0.125. The disease contrast was tested across the complete fitted gene background before the *STX11* result was extracted. The external criterion was a two-sided P<0.05 with lower expression in IPF. Reported log2 fold changes are the package’s prior-count-shrunk estimates. Compatible two-sided confidence intervals were not available from the retained quasi-likelihood outputs.

Two sensitivity analyses were conducted within the discovery dataset. First, raw counts were obtained from a subsequently accessed expression matrix for the same 40 discovery donors. Counts from 1,670 annotated transitional cells with mitochondrial transcript percentages below 20% were summed within each donor. A TMM-normalised, robust edgeR analysis used the discovery model’s covariate specification and a 3,549-gene background with the fixed target-retention gate. Second, a post hoc analysis restricted the original donor-level mean expression data to donors aged 43–71 years, retaining 30 donors. This analysis used the discovery model’s covariate specification and HC3 inference with 23 residual degrees of freedom. The count-based sensitivity analysis and the original mean-expression analysis used different expression measurements from the same 40-donor cohort.

A post hoc sensitivity analysis applied DecontX (version 1.10.0; R 4.6.2) [19] separately to each external-dataset library, using all source-annotated singlet nuclei and their cell-type labels. Corrected transitional-population counts were aggregated for the same 25 donors and analysed using the original gene background and age- and sex-adjusted edgeR model. TMM normalisation factors and dispersions were re-estimated from the unrounded corrected counts.

Disease associations across alveolar states were compared in two paired analyses in the external dataset, using AT2 and AT1 as the respective reference populations. For each comparison, the transitional and reference populations each had to contribute at least 10 nuclei, 10,000 raw UMIs and 2,000 detected genes per donor. Both comparisons included 24 donors. The count model contained donor fixed intercepts, a transitional-state indicator and its interactions with disease, age and sex. The target contrast was the IPF–control difference in the transitional/reference log2 expression ratio. Complete-background edgeR quasi-likelihood tests used 11,019 genes for the AT2 comparison and 8,081 genes for the AT1 comparison. BH adjustment retained the four originally designated dataset–comparison combinations. The two corresponding comparisons in the discovery dataset were not performed following design review and remained undefined. For the transitional-versus-AT1 comparison, the candidate cohort with complete smoking information had no overlap in age ranges between the IPF and control groups.

### Relative abundance of transitional populations

Composition analyses used source-specific adult cohorts with at least 100 captured cells or nuclei across AT1, AT2 and transitional states and complete model covariates. Donors with zero transitional-state counts were retained. A donor-level beta-binomial model with a logit link modelled transitional-state counts versus combined AT1 and AT2 counts using glmmTMB [20]. Both models adjusted for age and sex. The model for the discovery dataset additionally adjusted for processing site and observed ever-smoking status. Models specified constant dispersion and no zero-inflation component.

A one-degree-of-freedom likelihood-ratio test compared models with and without IPF. Profile-likelihood 95% confidence intervals were calculated, and BH adjustment was applied across the two sources. The estimand was the odds of a captured cell or nucleus belonging to the transitional population relative to AT1/AT2 within these selected labels. Leave-one-donor-out analyses retained the model specification and assessed coefficient stability.

### Transcriptional program analysis

Transcriptional program analyses used transitional-population expression data from 25 donors in the external dataset. Filtering with the filterByExpr settings specified above and diagnosis as the grouping variable yielded a TMM-normalised background of 7,357 genes. *STX11* did not pass this routine filter and was excluded from the program-testing background. A complete edgeR quasi-likelihood fit included disease, age and sex.

Reference sets comprised human AEC1-enriched and PATS-like-enriched genes reported by Kobayashi et al. in their analysis of GSE135893 (Supplementary Table 1, columns M and L, respectively) [3], together with the Hallmark transforming growth factor β (TGF-β) signalling set from MSigDB 2026.2.Hs [21]. Human gene lists were harmonised against the HGNC record retrieved on 27 October 2026 [22], and *STX11* was removed from the reference lists before testing.

Competitive testing used limma::camera on the complete edgeR fit, with inter.gene.cor=0.01, use.ranks=FALSE, allow.neg.cor=FALSE and sort=FALSE [23]. At least 20 testable members were required for each gene set, and BH adjustment covered the three programs. Test direction describes disease-associated expression relative to other genes in the testing background, rather than absolute program activity or a normalised enrichment score. Shared and unique AT1/PATS-like members were described using all available saved gene coefficients. These partitions were descriptive; no additional subset test or *STX11*–program association analysis was performed.

### Spatial transcriptomic analysis

Spatial data comprised 19 sections from 12 tissue blocks in four IPF donors. Spots were retained according to the tissue and quality criteria specified in the source study, including nCount_RNA>350, mitochondrial percentage <30% and haemoglobin percentage <30% [13]. Pathology annotations were available for 12 sections. “Diseased” and “Suspect Fibrosis” were grouped as fibrotic regions, with “Normal Alveolar and Other” as the comparison category. Donor-region pools required at least 20 quality-controlled spots. Counts were aggregated within these groups and normalised by TMM. Log2 counts per million (logCPM) were calculated with prior.count=2.

Matched-block comparisons required at least 20 quality-controlled spots in each region within the same donor and tissue block. Counts were aggregated by block and region and normalised separately from the pooled donor-region analysis. Fibrotic-minus-comparison logCPM differences were averaged with equal weight across eligible blocks for each donor. Pooled-region and equal-block summaries therefore estimate different quantities. A post hoc two-sided one-sample t-test assessed the mean donor-level matched-block difference against zero, with a 95% confidence interval. Pooled donor-region summaries remained descriptive.

### *STX11* detection and cellular RNA distribution

A transitional cell or nucleus was classified as *STX11*-positive if its raw *STX11* count exceeded zero. For donors with detectable *STX11* in the transitional population, the fractions of *STX11* counts contributed by the highest-count cell or nucleus and by the five highest-count cells or nuclei were calculated. A fixed 16-gene panel assessed alveolar, epithelial and immune-marker co-detection alongside *STX11*, retaining the original cell classifications and inclusion criteria.

AT1 detection used *AGER*, and AT2 detection used any of *SFTPC*, *SFTPB*, *SFTPA1* or *ABCA3*. The epithelial panel comprised *EPCAM*, *KRT8*, *KRT18*, *KRT19* and *CLDN4*. The immune panel comprised *PTPRC*, *LST1*, *TYROBP*, *FCER1G*, *CD3D* and *CD79A*.

For broader cellular-source descriptions, all available quality-controlled cells or nuclei from the expression-analysis donors were mapped from author labels to nine fixed groups. Each group’s fraction of captured *STX11* counts was calculated within donor and summarised with equal donor weight. An uncaptured group contributed zero to the captured fraction and had undefined within-group expression. These fractions quantify platform-specific captured RNA.

### Statistical analysis

Statistical Analyses used R 4.5.2, edgeR 4.8.2, limma 3.66.0 [24] and glmmTMB 1.1.15.2, as applicable. Analysis-specific models, covariates and testing procedures are described in the corresponding sections above. Tests were two-sided where applicable. BH-adjusted values are denoted q and interpreted within their stated analysis families. Nominal P values were reported for sensitivity analyses and the additional spatial test. The analysis code (v1.0.0) is available for peer review on Zenodo (draft record 23988677).

### Ethics statement

This study reanalysed publicly available, de-identified human lung transcriptomic datasets and did not involve new participant recruitment, sample collection or clinical interventions. The public datasets were first obtained for this study in July and August 2026. Neither author had access to information that could identify individual donors during or after data collection.

Additional ethical approval and informed consent were not required for this secondary analysis.

### AI use statement

ChatGPT (OpenAI) was used solely to improve the grammar, clarity, and readability of the manuscript. The authors reviewed and revised the suggested edits to ensure that they preserved the intended scientific meaning and take full responsibility for the final manuscript.

## Results

### Analysis populations

The discovery analysis included 25 donors with IPF and 15 controls; the external expression analysis included 16 donors with IPF and nine adult controls (Table 1; S1 Table). Median ages in the IPF and control groups were 65 versus 40 years in the discovery cohort and 65 versus 54 years in the external cohort. The external expression cohort comprised 28 libraries merged into 25 donors and 2,591 transitional-state nuclei. Composition analyses included 34 and 24 donors from the discovery and external datasets, respectively, and spatial comparisons included four IPF donors. Membership overlapped across analyses within each dataset.

**Table 1.** Characteristics of donors in the primary expression analyses.

| **Characteristic** | **Discovery<br>Control** | **Discovery<br>IPF** | **External<br>Control** | **External<br>IPF** |
|---|---|---|---|---|
| Donors, n | 15 | 25 | 9 | 16 |
| Age, median (Q1–Q3), years | 40 (29.5–55) | 65 (59–68) | 54 (33–64) | 65 (59.75–67) |
| Age range, years | 19–71 | 43–74 | 21–73 | 40–70 |
| Female, n | 6 | 8 | 4 | 5 |
| Male, n | 9 | 17 | 5 | 11 |
| Smoking: no, n | 4 | 4 | — | — |
| Smoking: yes, n | 8 | 21 | — | — |
| Smoking: unknown, n | 3 | 0 | — | — |
| Processing site: TGen, n | 2 | 8 | — | — |
| Processing site: Vanderbilt, n | 13 | 17 | — | — |

Discovery, GSE227136; external, GSE279404. Age is reported as median (first–third quartile) and range. A dash indicates a category not applicable to the dataset or a covariate not collected in its retained metadata. Unknown smoking was a separate category in the discovery model. Clinical covariates for the external dataset follow the individual GEO records. This table describes the 40-donor discovery and 25-donor external expression cohorts. Composition and paired-state analyses used different eligible sets, with overlapping donor membership.

### *STX11* expression was lower in transitional alveolar populations in both resources

*STX11* was the only gene meeting the discovery threshold among the 6,995 supplied genes. The adjusted IPF–control difference in donor-mean normalised log2 expression was −0.231 (95% CI −0.310 to −0.152; P=1.15×10^−6^; q=0.00807; Fig 1A and 1D). External count-based analysis supported lower expression, with a log2 fold change of −1.727 (P=1.13×10^−4^; Fig 1B; S2 Table). After ambient RNA correction, the log2 fold change was −1.753 (P=1.35×10^−4^; S2 Table).

**Fig 1.**
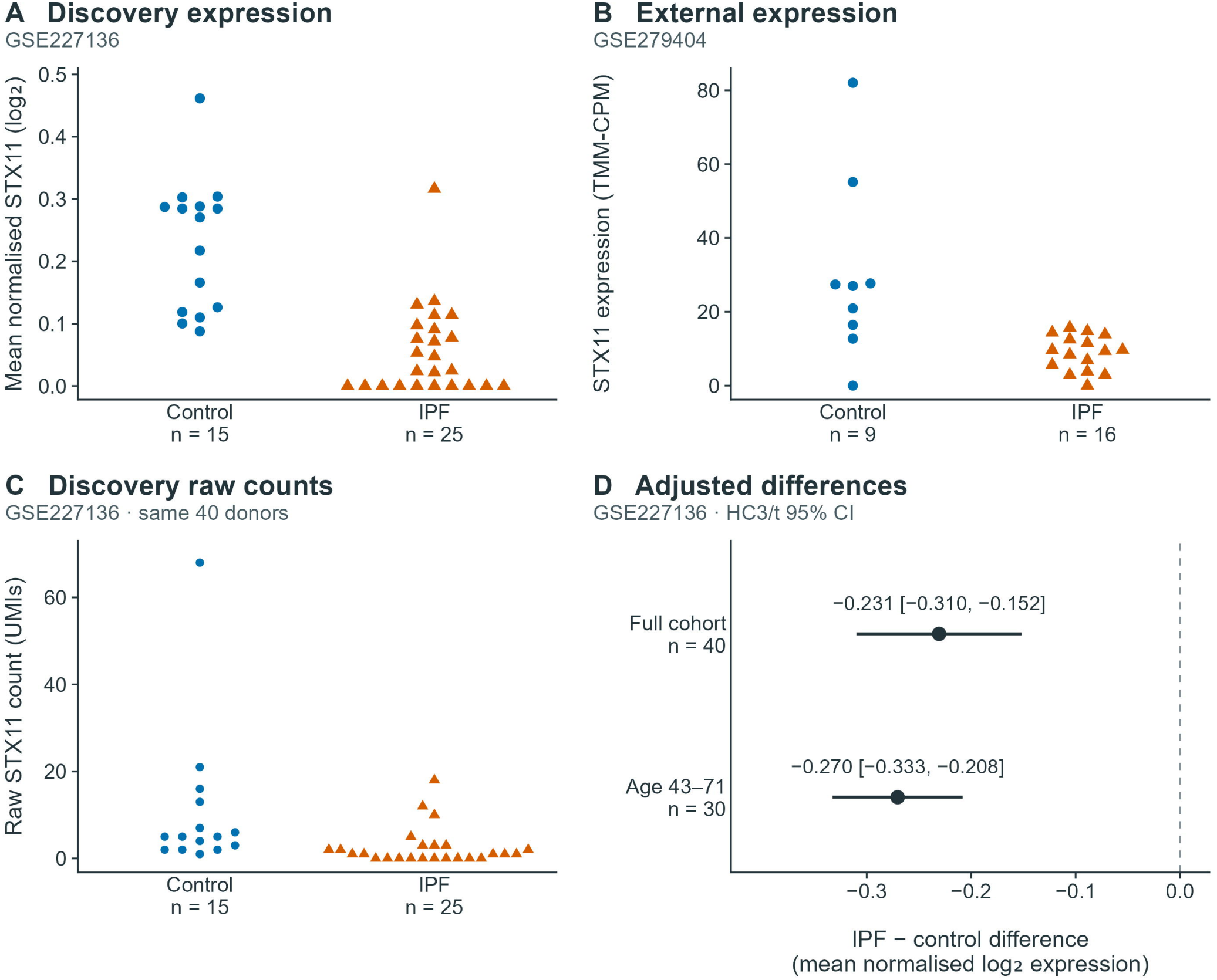
Donor-level *STX11* expression and same-source sensitivity analyses. (A) Author-normalised mean log2 expression in the discovery cohort (GSE227136; 15 controls and 25 IPF donors). (B) TMM-normalised counts per million in the external cohort (GSE279404; nine controls and 16 IPF donors). Plotted values are descriptive; the full-background quasi-likelihood disease test adjusts for age and sex. (C) Raw *STX11* counts from the subsequently accessed expression matrix for the same 40 discovery donors, including zeros. (D) Adjusted differences and HC3/t-based 95% confidence intervals for the discovery and 43–71-year age sensitivity analyses. Panels A–C use different expression scales. Blue circles denote controls and vermilion triangles denote donors with IPF. Each point in A–C represents one donor; horizontal jitter separates overlapping points.

The discovery coefficient remained negative in all 40 leave-one-donor-out analyses, ranging from −0.245 to −0.214. Count-based sensitivity analysis in the same discovery donors also showed lower *STX11* expression (log2 fold change −2.179; P=8.31×10^−4^; Fig 1C; S2 Table). Restricting the author-mean analysis to ages 43–71 years retained a negative association in 23 IPF and seven control donors (adjusted difference −0.270; 95% CI −0.333 to −0.208; P=5.50×10^−9^; Fig 1D; S2 Table). Within this age range, the median age was 65 years in the IPF group and 55 years in controls.

Paired analyses in the external dataset (S3 Table) yielded log_2_ interaction estimates of −0.786 for transitional versus AT2 (*P*=0.0321, *q*=0.128) and −0.546 for transitional versus AT1 (*P*=0.143, *q*=0.287). The paired expression values and within-donor differences are shown in S1 Fig.

### Transitional populations occupied a larger relative share of selected alveolar states in IPF

Composition analyses included 14 IPF and 20 control donors in the discovery dataset and 15 IPF and nine control donors in the external dataset. After covariate adjustment, the odds of the transitional state relative to AT1 plus AT2 were higher in IPF: OR 8.80 (95% profile-likelihood CI 3.14–24.06; q=7.52×10^−5^) in the discovery dataset and OR 4.65 (95% CI 2.37–9.41; q=6.20×10^−5^) in the external dataset (Fig 2A–2C; S4 Table).

**Fig 2.**
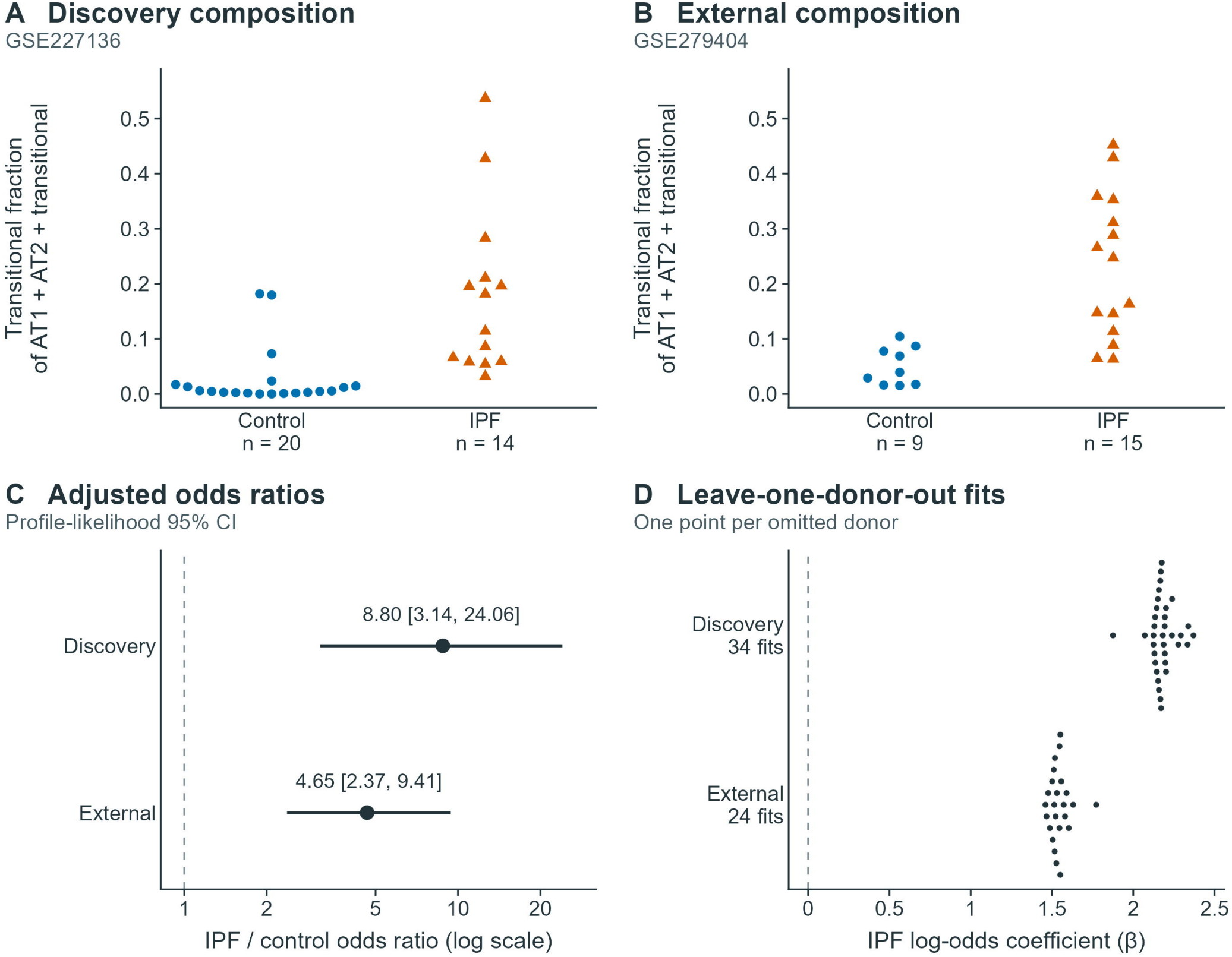
Relative transitional-state composition and leave-one-donor-out stability. (A,B) Captured transitional fractions among AT1, AT2 and transitional cells or nuclei in the discovery dataset (GSE227136; 20 controls, 14 IPF) and external dataset (GSE279404; nine controls, 15 IPF), respectively, including zero transitional counts. (C) Adjusted composition odds ratios and profile-likelihood 95% confidence intervals on a logarithmic axis. (D) Disease coefficients from 34 and 24 leave-one-donor-out fits in the discovery and external datasets, respectively, with one point per fitted omission analysis. Composition cohorts differ from the expression cohorts. In A and B, blue circles denote controls and vermilion triangles denote donors with IPF. In C and D, the discovery and external datasets are shown on separate rows.

All 58 leave-one-donor-out fits yielded positive disease coefficients (Fig 2D). The corresponding odds ratios ranged from 6.52 to 10.70 in the discovery dataset and from 4.30 to 5.88 in the external dataset (S4 Table).

### The external transitional population showed lower AT1 and higher PATS-like signatures

Competitive testing within the transitional population in the external dataset showed a lower AT1 signature (380 testable members; q=6.45×10^−10^) and a higher PATS-like signature (441 members; q=6.45×10^−5^) in IPF (Fig 3A; S5 Table).

**Fig 3.**
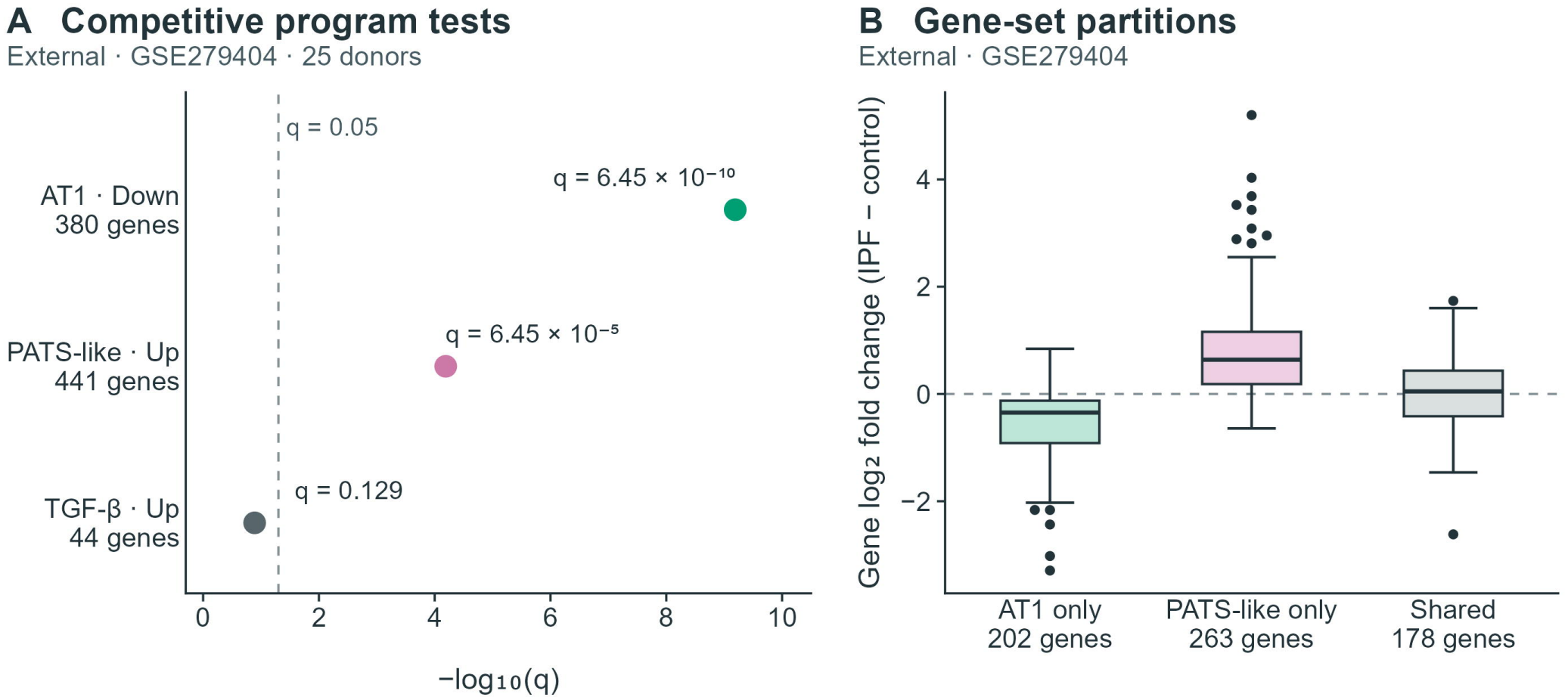
Disease-associated transcriptional programs and shared gene membership. (A) −log10 BH-adjusted P values for three competitive tests in 25 donors from the external dataset (GSE279404), with direction and number of testable genes. The dashed line denotes q=0.05. Each set was evaluated relative to its complement in the 7,357-gene background. (B) Disease log2 fold changes for all 202 AT1-only, 263 PATS-like-only and 178 shared genes. Boxes show medians and lower and upper Tukey hinges; whiskers extend to the most extreme observations within 1.5 times the hinge-to-hinge distance, with more extreme observations plotted individually. These distributions summarise gene coefficients, not donor observations or confidence intervals.

The AT1 and PATS-like sets shared 178 testable genes. Among unique members, 169 of 202 AT1 genes had negative disease coefficients, whereas 222 of 263 PATS-like genes had positive coefficients. Median log2 fold changes were −0.347 for AT1-only genes, +0.639 for PATS-like-only genes and +0.048 for shared genes (Fig 3B; S5 Table).

### *STX11* expression was lower in fibrotic regions within IPF lungs

Pooled spatial comparisons showed lower *STX11* logCPM in fibrotic than in alveolar/other regions in each of the four IPF donors. Eight tissue blocks from these donors met the matched-region criteria. Seven within-block differences were negative and one was positive. Equal-block mean differences were negative in all four donors. The mean difference across donors was −0.355 logCPM (95% CI −0.646 to −0.063; two-sided P=0.0306; Fig 4; S6 Table).

**Fig 4.**
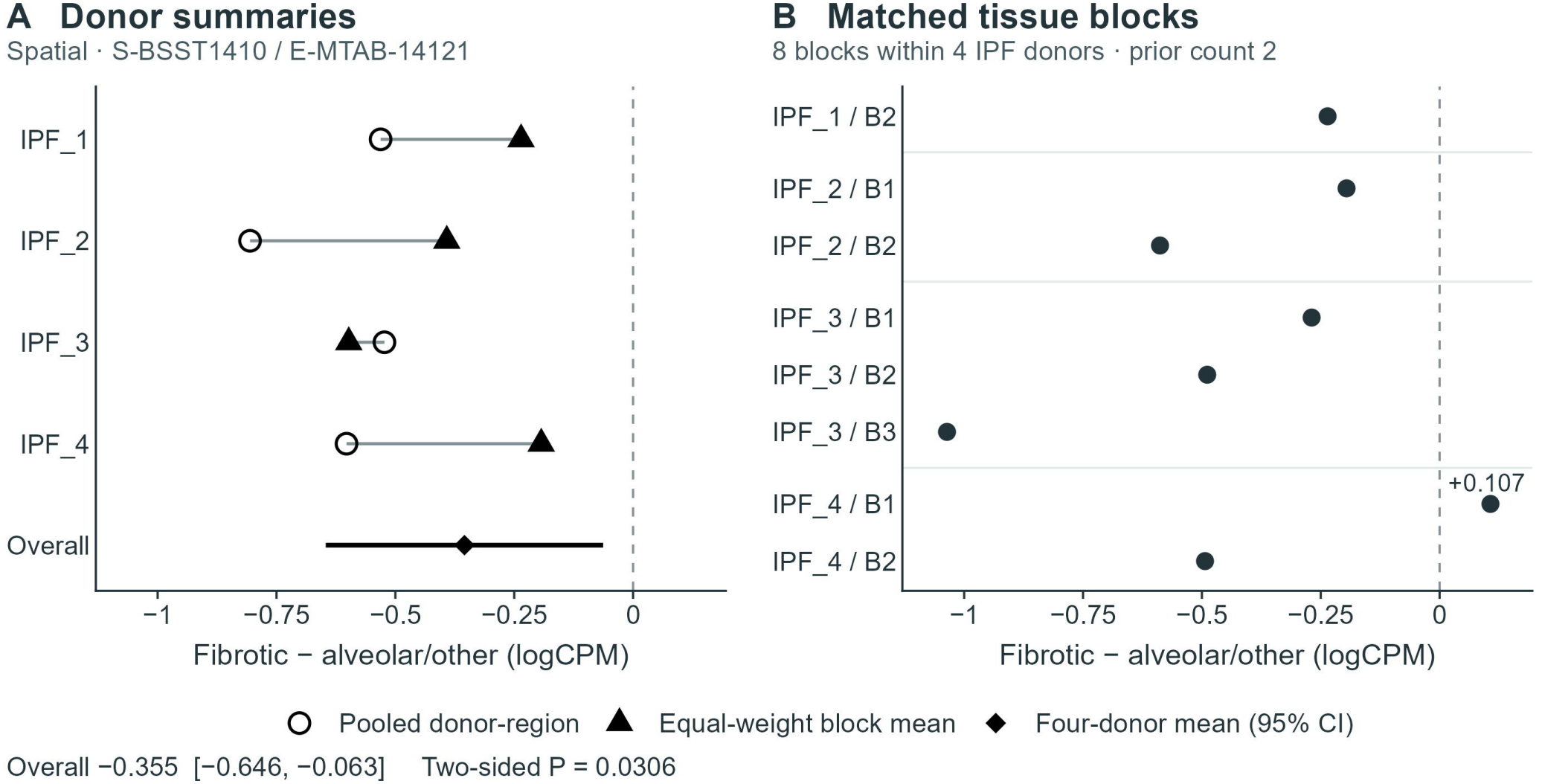
Regional *STX11* differences in spatial transcriptomic samples. (A) For each of the four IPF donors, an open circle shows the pooled donor-region difference and a filled triangle shows the mean of the matched-block differences, with each eligible block weighted equally. Lines connect the two summaries for each donor. Both summaries express fibrotic-minus-alveolar/other differences in logCPM and use distinct normalisation backgrounds. In the summary row, the diamond shows the equally weighted mean of the four donor-level matched-block differences, and the horizontal line shows its 95% confidence interval. (B) All eight eligible within-block contrasts grouped by donor, including the positive contrast. Both regions required at least 20 quality-controlled spots per block. Fibrotic regions combine “Diseased” and “Suspect Fibrosis”; the comparison is “Normal Alveolar and Other.” logCPM uses prior.count=2. The mean donor-level matched-block difference was assessed using a two-sided one-sample Student’s t-test (n=4 donors; P=0.0306).

### Transitional-state *STX11* detection was sparse and myeloid cells contributed the largest captured fraction

*STX11* was detected in 180 of 1,670 transitional cells (10.8%) in the discovery count matrix and in 225 of 2,591 transitional nuclei (8.7%) in the external dataset. At least one positive cell or nucleus was observed in 30 of 40 discovery donors and 23 of 25 external donors (S7 Table). Among these donors, the median fraction of transitional-population *STX11* counts contributed by the highest-count cell or nucleus was 50% in the discovery dataset and 25% in the external dataset (Fig 5A and 5B). The corresponding median fractions for the five highest-count cells or nuclei were 100% and 85.7% (S7 Table).

**Fig 5.**
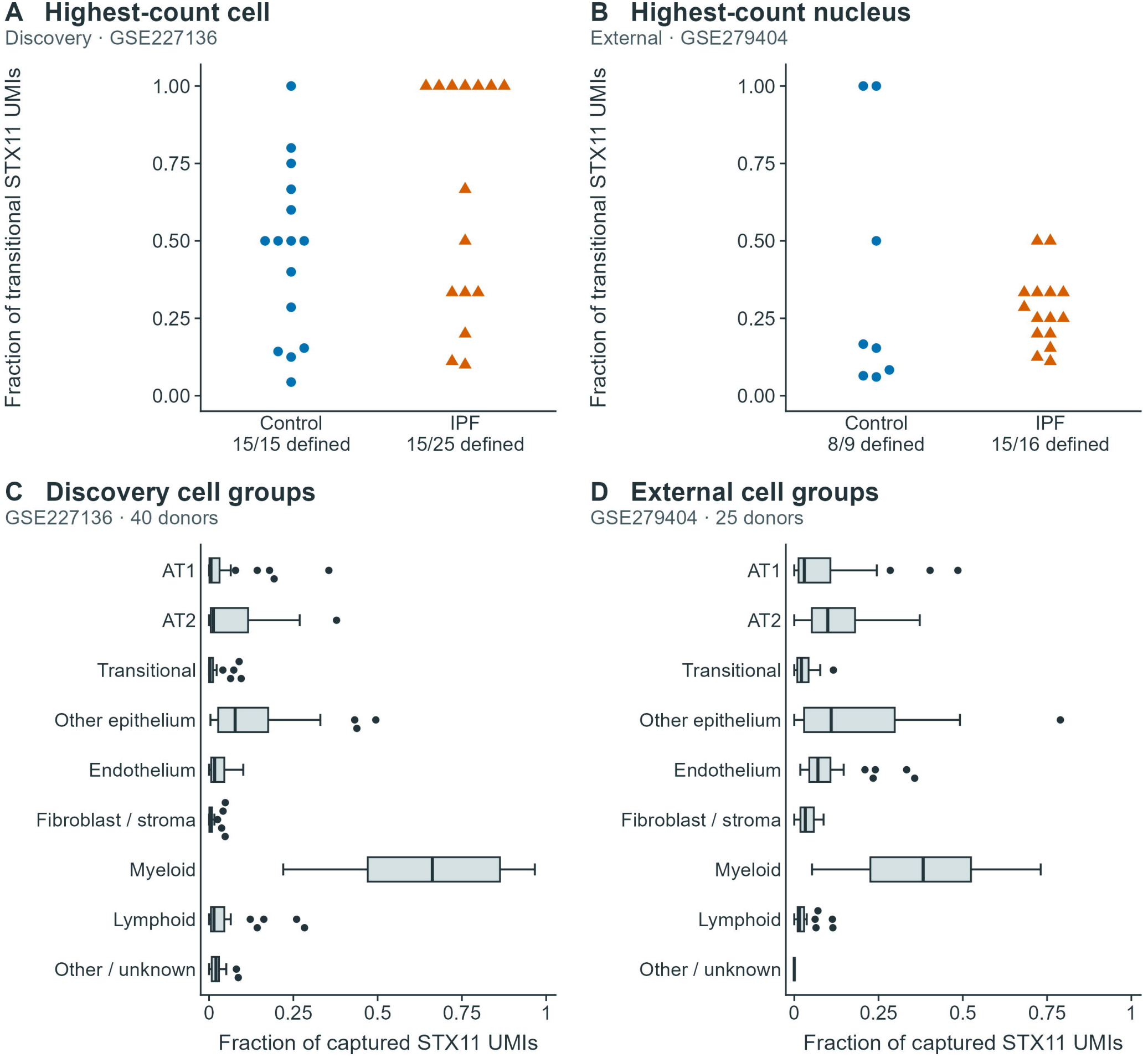
Target-count concentration and captured cellular sources of *STX11*. (A,B) Fraction of each donor’s transitional-state *STX11* counts contributed by its highest-count cell or nucleus in the discovery dataset (GSE227136) and external dataset (GSE279404), respectively. The discovery cohort includes 40 donors, of whom 30 have nonzero target counts; the external cohort includes 25 donors, of whom 23 have nonzero target counts. Fractions are plotted for target-positive donors. Zero-target donors remain in the expression analyses and source data, with this conditional fraction recorded as undefined. Blue circles denote controls and vermilion triangles denote donors with IPF. (C,D) Donor-level captured *STX11* fractions across nine broad author-derived groups, using all 40 discovery and 25 external expression-analysis donors, respectively. Boxes show medians and lower and upper Tukey hinges; whiskers extend to the most extreme observations within 1.5 times the hinge-to-hinge distance, with more extreme observations plotted individually. An uncaptured group contributes zero to the captured fraction and has undefined within-group expression. Fractions quantify RNA captured by each platform, not absolute tissue production or directly comparable capture efficiencies.

At least one predefined epithelial-panel marker was detected in all 180 *STX11*-detected cells in the discovery dataset and in 200 of 225 *STX11*-detected nuclei in the external dataset. Immune-panel transcripts were also detected in 12 and 30 of these cells or nuclei, respectively (S7 Table).

Across captured lineages from the same donors, myeloid cells contributed the largest donor-averaged share of *STX11* counts: 66.2% in the discovery dataset and 39.1% in the external dataset. Annotated transitional populations contributed 1.28% and 3.12%, respectively (S7 Table). Fig 5C and 5D show the distributions across donors.

## Discussion

Within annotated transitional alveolar epithelial populations, *STX11* expression was lower in donors with IPF than in non-fibrotic controls. Of the 6,995 genes examined in the single-cell discovery dataset of 40 donors, *STX11* was the only gene to meet the discovery threshold. A targeted comparison in a separate single-nucleus dataset of 25 donors also showed lower expression in IPF. These donor-level findings extend the previously reported association in whole-lung tissue [8,9] to the transitional alveolar populations annotated in each dataset.

Previous experiments showed that *STX11* overexpression suppressed activation of cultured human lung fibroblasts through mechanisms involving SNAP25, autophagy and PI3K/AKT/mTOR signalling. Overexpression before bleomycin exposure also attenuated subsequent lung fibrosis in mice [9]. Given the role of transitional epithelial states in alveolar repair [3–6], the lower expression observed in the human populations examined here raises the question of whether syntaxin 11 also influences epithelial differentiation after injury.

In both datasets, transitional cells or nuclei accounted for a larger share of the captured AT1, AT2 and transitional populations in IPF. The direction of this compositional difference persisted when donors were omitted one at a time (S4 Table). The greater relative representation of transitional populations is consistent with reports of transitional or aberrant epithelial cells accumulating in fibrotic lungs [3–6]. The present study adds a molecular observation to this change in composition. The population that was more prominent among the sampled alveolar states in IPF also showed lower donor-level *STX11* expression. This distinction matters for interpreting whole-lung measurements, to which both cellular abundance and expression within cell types contribute.

The external dataset further characterised the transitional population in which *STX11* expression was lower. In the same 25 donors, competitive testing of human alveolar reference signatures [3] showed a lower AT1-enriched signature and a higher PATS-like signature in IPF. Although the two gene sets overlap, most genes unique to the AT1 set had negative IPF–control expression estimates, whereas most genes unique to the PATS-like set had positive estimates (S5 Table). The gene-set analysis excluded *STX11* itself. These opposing signatures place the *STX11* finding in the context of a broader difference in transcription associated with alveolar differentiation.

Matched tissue blocks provided a regional comparison within individual IPF lungs. *STX11* expression was lower in fibrotic than in alveolar/other regions in seven of eight blocks, and the mean within-block difference was negative in each of the four donors. In the cellular datasets, myeloid cells contributed the largest fraction of captured *STX11* RNA, whereas transitional populations contributed a small fraction. The regional difference in tissue expression may therefore reflect both the mix of cell types and differences in their expression of *STX11*.

The discovery and external datasets profiled whole cells and nuclei, respectively, using study-specific annotations. Their agreement is clearest for the direction of the *STX11* association, which persisted in the discovery sensitivity analyses and after ambient RNA correction in the external dataset. Paired comparisons in the external dataset left open whether the IPF-associated reduction was greater in transitional populations than in AT1 or AT2 populations. In the discovery dataset, differences in age distribution and limited overlap in covariate profiles persisted after age restriction, leaving scope for residual confounding in the adjusted comparisons.

Within the transitional populations, *STX11* detection was sparse. Epithelial marker transcripts were detected in most *STX11*-positive cells or nuclei, and immune marker transcripts were detected in a smaller subset. Localising *STX11* RNA and syntaxin 11 protein alongside these markers in lung tissue could distinguish epithelial expression from signal in neighbouring immune cells. Alveolar repair models could test whether altering *STX11* expression affects the persistence of transitional markers or the acquisition of mature AT1 features.

## Conclusions

*STX11* expression was lower within annotated transitional alveolar populations in two human IPF datasets. This association accompanied a higher relative representation of transitional populations and, in the external dataset, lower AT1-enriched and higher PATS-like competitive signatures. These findings extend the previously reported lung-tissue association to an alveolar cellular context and provide a basis for investigating *STX11* in epithelial repair.

## Acknowledgments

The authors thank the investigators who generated and publicly shared the datasets analysed in this study.

## Supporting information

**S1 Fig. Paired state expression and descriptive within-donor differences.** Each comparison includes 24 donors from the external dataset (GSE279404; 15 with IPF and nine controls). (A,C) Paired reference-state and transitional-state *STX11* logCPM values within each donor, using AT2 and AT1 as the respective references. Lines connect states from the same donor. (B,D) Transitional-minus-reference logCPM differences for each donor. Blue circles denote controls and vermilion triangles denote donors with IPF. logCPM uses prior.count=2. These descriptive differences are distinct from the covariate-adjusted interaction coefficients reported in the Results.

**S1 Table. Data sources and analysis populations.** Source datasets, inclusion and exclusion records, analysis-specific donor membership, donor and library mappings, and donor characteristics. Analysis sets have overlapping membership.

**S2 Table. Discovery and targeted *STX11* expression results.** The table lists all 6,995 genes included in the discovery analysis, donor-level *STX11* expression measurements and *STX11* effect estimates from both datasets. Sensitivity analyses include count-based and age-restricted analyses in the discovery dataset and ambient RNA correction in the external dataset.

**S3 Table. State interactions and paired descriptions.** Four originally designated dataset–comparison combinations, including two completed tests in the external dataset and two unexecuted comparisons in the discovery dataset, together with paired descriptive expression and design-support records. The original four-slot adjustment is retained.

**S4 Table. Relative alveolar composition and donor omission analyses.** The two composition models, donor eligibility and membership, and all 58 saved leave-one-donor-out fits. The denominator comprises captured AT1, AT2 and transitional cells or nuclei.

**S5 Table. Transcriptional programs and gene membership.** Three fixed competitive program tests, reference-set origins and coverage, all 7,357 background-gene records, shared and unique AT1/PATS-like members, and saved marker context. *STX11* is absent from the program-testing background.

**S6 Table. Spatial regions, matched tissue blocks and donor-level inference.** Source-section mappings, regional eligibility, pooled donor-region results, all eight eligible within-block contrasts, four donor-level matched-block summaries, and the overall mean donor-level regional difference with its 95% confidence interval and two-sided P value. Control-section mappings provide source context. Pooled-region and matched-block results retain their distinct normalisation backgrounds and weights.

**S7 Table. *STX11* detection and captured cellular sources.** The table reports the numbers and percentages of *STX11*-positive transitional cells and nuclei in the discovery and external datasets, respectively. For donors with detectable *STX11* in the transitional population, it reports the fractions of that population’s *STX11* counts contributed by the highest-count cell or nucleus and by the five highest-count cells or nuclei. The table also includes marker co-detection, quality-control data and the share of captured *STX11* counts contributed by each of nine broad cell groups.

## References

1. Sisson TH, Mendez M, Choi K, Subbotina N, Courey A, Cunningham A, et al. Targeted injury of type II alveolar epithelial cells induces pulmonary fibrosis. Am J Respir Crit Care Med. 2010;181(3):254–263. doi: 10.1164/rccm.200810-1615OC.

2. Barkauskas CE, Cronce MJ, Rackley CR, Bowie EJ, Keene DR, Stripp BR, et al. Type 2 alveolar cells are stem cells in adult lung. J Clin Invest. 2013;123(7):3025–3036. doi: 10.1172/JCI68782.

3. Kobayashi Y, Tata A, Konkimalla A, Katsura H, Lee RF, Ou J, et al. Persistence of a regeneration-associated, transitional alveolar epithelial cell state in pulmonary fibrosis. Nat Cell Biol. 2020;22(8):934–946. doi: 10.1038/s41556-020-0542-8.

4. Strunz M, Simon LM, Ansari M, Kathiriya JJ, Angelidis I, Mayr CH, et al. Alveolar regeneration through a Krt8+ transitional stem cell state that persists in human lung fibrosis. Nat Commun. 2020;11(1):3559. doi: 10.1038/s41467-020-17358-3.

5. Habermann AC, Gutierrez AJ, Bui LT, Yahn SL, Winters NI, Calvi CL, et al. Single-cell RNA sequencing reveals profibrotic roles of distinct epithelial and mesenchymal lineages in pulmonary fibrosis. Sci Adv. 2020;6(28):eaba1972. doi: 10.1126/sciadv.aba1972.

6. Adams TS, Schupp JC, Poli S, Ayaub EA, Neumark N, Ahangari F, et al. Single-cell RNA-seq reveals ectopic and aberrant lung-resident cell populations in idiopathic pulmonary fibrosis. Sci Adv. 2020;6(28):eaba1983. doi: 10.1126/sciadv.aba1983.

7. Bryceson YT, Rudd E, Zheng C, Edner J, Ma D, Wood SM, et al. Defective cytotoxic lymphocyte degranulation in syntaxin-11 deficient familial hemophagocytic lymphohistiocytosis 4 (FHL4) patients. Blood. 2007;110(6):1906–1915. doi: 10.1182/blood-2007-02-074468.

8. Cui Y, Ji J, Hou J, Tan Y, Han X. Identification of key candidate genes involved in the progression of idiopathic pulmonary fibrosis. Molecules. 2021;26(4):1123. doi: 10.3390/molecules26041123.

9. Huang G, Yang X, Yu Q, Luo Q, Ju C, Zhang B, et al. Overexpression of *STX11* alleviates pulmonary fibrosis by inhibiting fibroblast activation via the PI3K/AKT/mTOR pathway. Signal Transduct Target Ther. 2024;9(1):306. doi: 10.1038/s41392-024-02011-y.

10. Natri HM, Del Azodi CB, Peter L, Taylor CJ, Chugh S, Kendle R, et al. Cell-type-specific and disease-associated expression quantitative trait loci in the human lung. Nat Genet. 2024;56(4):595–604. doi: 10.1038/s41588-024-01702-0.

11. Natri HM, Del Azodi CB, Peter L, Taylor CJ, Chugh S, Kendle R, et al. Author Correction: Cell-type-specific and disease-associated expression quantitative trait loci in the human lung. Nat Genet. 2024;56(5):1034. doi: 10.1038/s41588-024-01765-z.

12. Ediga HH, Vemulapalli CP, Sontake V, Patel PK, Miyazaki H, Popov D, et al. Wilms tumor 1 impairs apoptotic clearance of fibroblasts in distal fibrotic lung lesions. J Clin Invest. 2025;135(15):e188819. doi: 10.1172/JCI188819.

13. Franzén L, Olsson Lindvall M, Hühn M, Ptasinski V, Setyo L, Keith BP, et al. Mapping spatially resolved transcriptomes in human and mouse pulmonary fibrosis. Nat Genet. 2024;56(8):1725–1736. doi: 10.1038/s41588-024-01819-2.

14. Squair JW, Gautier M, Kathe C, Anderson MA, James ND, Hutson TH, et al. Confronting false discoveries in single-cell differential expression. Nat Commun. 2021;12(1):5692. doi: 10.1038/s41467-021-25960-2.

15. MacKinnon JG, White H. Some heteroskedasticity-consistent covariance matrix estimators with improved finite sample properties. J Econom. 1985;29(3):305–325. doi: 10.1016/0304-4076(85)90158-7.

16. Benjamini Y, Hochberg Y. Controlling the false discovery rate: a practical and powerful approach to multiple testing. J R Stat Soc Series B Methodol. 1995;57(1):289–300. doi: 10.1111/j.2517-6161.1995.tb02031.x.

17. Chen Y, Chen L, Lun ATL, Baldoni PL, Smyth GK. edgeR v4: powerful differential analysis of sequencing data with expanded functionality and improved support for small counts and larger datasets. Nucleic Acids Res. 2025;53(2):gkaf018. doi: 10.1093/nar/gkaf018.

18. Robinson MD, Oshlack A. A scaling normalization method for differential expression analysis of RNA-seq data. Genome Biol. 2010;11(3):R25. doi: 10.1186/gb-2010-11-3-r25.

19. Yang S, Corbett SE, Koga Y, Wang Z, Johnson WE, Yajima M, et al. Decontamination of ambient RNA in single-cell RNA-seq with DecontX. Genome Biol. 2020;21:57. doi: 10.1186/s13059-020-1950-6.

20. Brooks ME, Kristensen K, van Benthem KJ, Magnusson A, Berg CW, Nielsen A, et al. glmmTMB balances speed and flexibility among packages for zero-inflated generalized linear mixed modeling. R J. 2017;9(2):378–400. doi: 10.32614/RJ-2017-066.

21. Liberzon A, Birger C, Thorvaldsdóttir H, Ghandi M, Mesirov JP, Tamayo P. The Molecular Signatures Database (MSigDB) hallmark gene set collection. Cell Syst. 2015;1(6):417–425. doi: 10.1016/j.cels.2015.12.004.

22. Seal RL, Braschi B, Gray K, McClay J, Tweedie S, Bruford EA. Genenames.org: the HGNC and PGNC resources in 2026. Nucleic Acids Res. 2026;54(D1):D1098-D1107. doi: 10.1093/nar/gkaf1229.

23. Wu D, Smyth GK. Camera: a competitive gene set test accounting for inter-gene correlation. Nucleic Acids Res. 2012;40(17):e133. doi: 10.1093/nar/gks461.

24. Ritchie ME, Phipson B, Wu D, Hu Y, Law CW, Shi W, et al. limma powers differential expression analyses for RNA-sequencing and microarray studies. Nucleic Acids Res. 2015;43(7):e47. doi: 10.1093/nar/gkv007.

