## Supplementary figures and images for "Lower *STX11* expression in transitional alveolar epithelial populations in idiopathic pulmonary fibrosis"

### Supplemental Figure 1

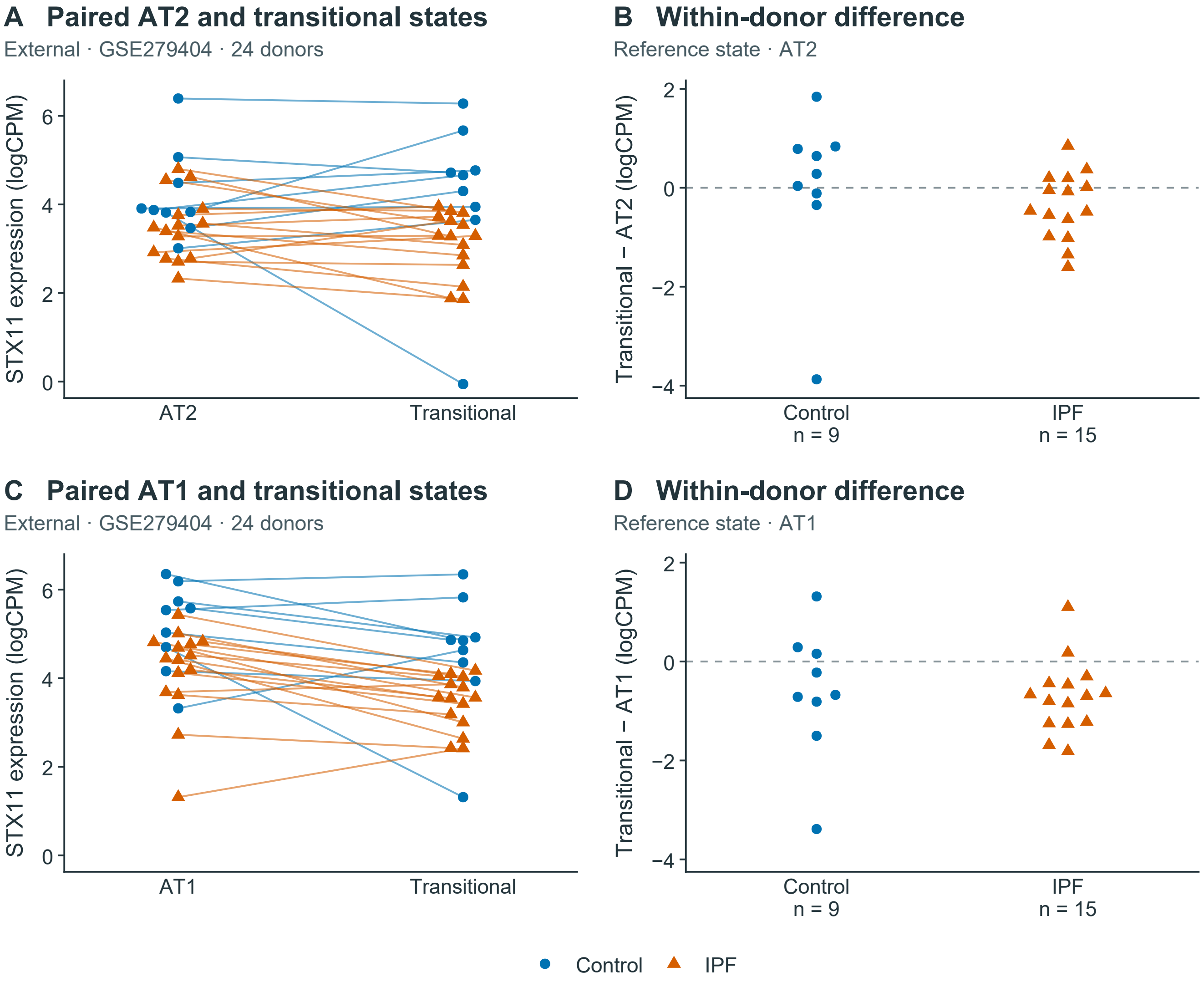

A Paired AT2 and transitional states
External · GSE279404 · 24 donors
STX11 expression (logCPM)
6
4
2
0
AT2
Transitional
B Within-donor difference
Reference state · AT2
Transitional − AT2 (logCPM)
2
0
−2
−4
Control
n = 9
IPF
n = 15
C Paired AT1 and transitional states
External · GSE279404 · 24 donors
STX11 expression (logCPM)
6
4
2
0
AT1
Transitional
D Within-donor difference
Reference state · AT1
Transitional − AT1 (logCPM)
2
0
−2
−4
Control
n = 9
IPF
n = 15
Control
IPF
